# Learning Pseudoword–Action Associations: Neural Changes during Passive Listening across Learning, Sleep, and Retrieval

**DOI:** 10.64898/2026.12.17.774583

**Authors:** Alexandra M. Razorenova, Anna A. Pavlova, Andrey O. Prokofyev, Boris V. Chernyshev, Tatiana A. Stroganova

## Abstract

During word learning, novel phonological word forms become associated with specific referents, but it remains unclear how offline consolidation and subsequent practice contribute to the incorporation of newly acquired associations into neural responses to the pseudowords themselves. Here, 26 participants learned eight pseudoword–action associations through trial-and-error learning with feedback, distributed across two days. Four auditory pseudowords were associated with movements involving specific body parts, whereas another four served as controls. MEG evoked responses to passively presented pseudowords were recorded before and after learning on Day 1, after overnight sleep, and following additional retrieval practice on Day 2. Source reconstruction was performed using individual structural MRI scans. Following Day 1 learning, evoked responses to both pseudoword types showed comparable attenuation, localized primarily to bilateral auditory cortex, consistent with familiarization with the newly learned phonological forms. This attenuation was markedly reduced after overnight sleep, but re-emerged with greater intensity following further retrieval on Day 2, exceeding its magnitude at the end of Day 1. Against this background of reduced population-level activity, a differential response to action-related pseudowords emerged after overnight sleep and further retrieval: movement-associated pseudowords elicited stronger evoked responses than control pseudowords in the left anterior temporal and somatosensory cortices. These findings suggest that familiarization-related response suppression can coexist with increasingly differentiated neural activity to the individual pseudowords. They further demonstrate that additional retrieval following an overnight interval is necessary for acquired action associations to become spontaneously reactivated during passive processing of the corresponding spoken word forms.

## INTRODUCTION

How newly learned words are transformed from initial, labile memory traces into stable lexical-semantic representations remains a central question in the neuroscience of language learning. Complementary learning systems accounts propose that novel word forms can be encoded rapidly, whereas their integration into long-term neocortical memory develops more gradually through offline consolidation, with overnight sleep playing an important role (Davis & Gaskell, 2009). Consistent with this distinction, newly learned word forms can often be recognized immediately after training, whereas evidence of their integration into the existing lexical system, notably lexical competition with established words, typically emerges only after a delay that includes sleep (Dumay & Gaskell, 2007; Tamminen & Gaskell, 2013; Wang et al., 2017; see also Palma & Titone, 2021). Newly learned associations between a word form and its lexical representation may therefore initially depend on episodic memory before becoming integrated into a distributed lexical-semantic cortical network (Bakker et al., 2015b; Takashima et al., 2014). Successful word form recognition by itself does not guarantee that encountering a recently learned word form automatically triggers reactivation of the cortical representations associated with it.

As for established spoken words, substantial electrophysiological literature has shown that such reactivation of the stored memory traces occurs even during passive processing, i.e., in the absence of an explicit task or focused attention to the auditory input. In passive auditory paradigms, a stronger mismatch negativity (MMN) to words compared to acoustically matched pseudowords has been interpreted as reflecting activation of long-term lexical memory traces, with sources localized primarily to left superior temporal cortex (Pulvermüller et al., 2001; Shtyrov & Pulvermüller, 2002; Pulvermüller et al., 2004; Shtyrov et al., 2008). More recent MEG work showed that lexical differences between spoken words and pseudowords can emerge remarkably rapidly, within ∼50 ms after the acoustic information required for word recognition becomes available (MacGregor et al., 2012). Moreover, passive processing of an isolated spoken word can automatically engage modality-specific (sensory, motor) circuits related to its meaning (Grisoni et al., 2016; Shtyrov et al. 2014). For newly learned words, however, it remains unclear whether acquired lexical-semantic representations can likewise be spontaneously reactivated during passive processing, and how such expression changes as the underlying memory trace becomes stabilized.

Event-related potentials or fields (ERP/ERF) to spoken pseudowords measured before and after associative learning provide a direct way to track changes in their neural processing across learning stages. Spoken language is particularly relevant because it is the natural modality through which language is acquired, while the millisecond temporal resolution of electrophysiology makes it possible to determine when newly acquired information begins to influence processing of a spoken word form. Importantly, passive listening allows such changes to be examined without requiring participants to explicitly retrieve the acquired association. Leminen et al. (2023) highlighted ERP responses during passive listening as a useful means of tracking automatic aspects of memory-trace formation for newly learned words or word-like objects.

Auditory electrophysiological studies show that neural responses to novel word forms can be rapidly transformed to be more word-like after short passive exposure, even with no semantics learnt (Shtyrov et al., 2010; Shtyrov, 2011; Kimppa et al., 2015). These effects have been interpreted as evidence for rapid neocortical memory-trace formation resulting from perceptual familiarization and formation of a lexical representation of the word form (Shtyrov, 2011). Associative learning of novel spoken forms, through linking them to meanings or other learned representations, produces additional changes in their subsequent neural processing during passive listening (Vasilyeva et al., 2019, 2025; Razorenova et al., 2020; Shtyrov et al., 2021). However, little is known whether these rapidly emerging learning-related changes in the neural processing of spoken words are maintained beyond the initial learning episode.

Evidence from passive auditory paradigms examining the persistence of such changes across an overnight interval remains limited. Hawkins et al. (2015) reported enhanced MMN immediately after pseudowords had acquired meaning through consistent pairings with visual referents, whereas equally familiar pseudowords lacking referential associations showed no such effect. The semantic advantage persisted across the overnight interval, although on the second day it no longer predicted explicit knowledge of the learned associations. The authors suggested that the overnight consolidation promoted transformation of knowledge underlying auditory discrimination: it shifts from explicit episodic memory into more abstract representations. Fargier et al. (2014) examined learning-related changes in ERPs to isolated auditory pseudowords associated with either action-related or visual referents. Although neural responses were recorded before and after training on two consecutive days, reliable discrimination of the two semantic categories was reported only on the second day, following an overnight interval. This finding suggests that emergence of modality-specific neural responses to newly learned spoken forms may depend on processes occurring after the initial learning episode.

Compared with auditory learning of spoken forms, a substantially larger electrophysiological literature has examined learning-related changes in the processing of newly acquired visually presented words, including both immediate effects of learning and changes across an overnight interval. Studies of written word learning have shown that semantic processing effects can emerge rapidly, even following a single contextual exposure (Borovsky et al., 2010, 2012), or after several exposures within the initial learning session (Mestres-Missé et al., 2007). Studies comparing neural responses immediately after learning with those recorded 24 h later have further revealed several patterns of an overnight change. These include changes in theta- and beta-band responses (Bakker et al., 2015a), a reduction in N400 (a semantic-processing component) difference between novel and familiar words alongside the persistence of late positive component (LPC) effects of semantic priming (Bakker et al., 2015b), and the emergence of LPC semantic-priming effects only after a delay, which were not detectable immediately after learning (Liu & van Hell, 2020; Lei et al., 2022).

Importantly, many of these semantic effects were measured in tasks that explicitly required or encouraged retrieval of the acquired meanings, such as lexical decision, semantic-relatedness, or picture–word congruency judgments. Moreover, Ball et al. (2025) found semantic priming for newly learned words at a 1000-ms, but not at 200- or 450-ms, prime–target interval, raising the possibility that such effects depend on strategic semantic or episodic retrieval processes that benefit from longer processing intervals. Thus, despite the evidence that learning-related neural changes in visually presented words can emerge immediately or evolve across an overnight interval, it remains unclear whether newly acquired meanings are spontaneously reactivated during passive processing of the learned word forms, without explicit retrieval demands.

A further consideration is that active retrieval of newly acquired information is not merely a means of assessing memory: it can itself modify the underlying memory representation. Both distributing learning across multiple sessions (the spacing effect) and actively retrieving previously learned information (the testing effect) have been shown to promote long-term retention (Cepeda et al., 2006; Karpicke & Roediger, 2008; Rowland, 2014). Benefits of repeated retrieval have also been demonstrated specifically in vocabulary learning (Karpicke & Roediger, 2008; Nakata, 2017). Furthermore, retrieval can alter the content and organization of memory representations, rather than simply strengthen their existing form (Bridge & Paller, 2012). Retrieval-mediated reactivation has consequently been proposed as a mechanism that can promote memory consolidation through the formation and modification of hippocampal–neocortical representations (Antony et al., 2017). Thus, semantic retrieval during post-sleep testing may itself contribute to the strengthening and reorganization of newly acquired representations, making it difficult to attribute subsequent neural changes exclusively to offline processes occurring during the preceding interval (see Guskjolen & Cembrowski, 2023, for a broader review of the biological mechanisms of memory consolidation).

Taken together, the existing evidence raises three questions: whether newly learned spoken words spontaneously reactivate their acquired associations during passive processing; whether the neural expression of these associations changes across an overnight interval; and whether subsequent retrieval practice induces further changes. These questions remain insufficiently addressed by existing electrophysiological research, particularly in the domain of spoken-word learning.

We addressed these questions using a MEG paradigm that combined intensive associative learning of spoken pseudowords with repeated MEG recordings during passive auditory processing. Participants learned action-related pseudowords (APWs), each associated with a specific hand or foot movement, and non-action-related pseudowords (NPWs), all associated with the same non-movement response. MEG source imaging combined with individual MRI allowed us to examine the temporal and cortical distribution of neural responses to these pseudowords during passive listening, and thus to assess the expression of their newly acquired associations without requiring explicit retrieval of the associated actions. Responses were recorded before learning, immediately after initial acquisition, after the overnight interval before an additional retrieval practice, and following the retrieval practice. This sequence of measurements allowed us to distinguish learning-related changes in passive neural responses from those emerging across the overnight interval and those associated with subsequent retrieval practice.

## METHODS

### Participants

Twenty-eight adult native Russian speakers (mean age 25.7 years, range 20–38, 13 males) volunteered to take part in the experiment. All participants were right-handed as assessed by the Edinburgh Handedness Inventory, had normal hearing, and reported no history of neurological or psychiatric disorders. The study received approval from the Ethics Committee of the Moscow State University of Psychology and Education (Ethics Committee meeting protocol No. 6 dated November 30, 2021) and was conducted in accordance with the Declaration of Helsinki. Written informed consent was obtained from all participants before the experiment.

### Stimuli

Auditory stimuli consisted of novel pseudowords whose acoustic and phonetic properties were balanced while lexical status was manipulated through learning (for full description see Razorenova et al., 2020). Nine consonant–vowel (CV) syllables were combined to create eight disyllabic meaningless word-forms (C1V1 C2V2) that conformed to Russian phonetics and phonotactics. During associative learning, four pseudowords were paired with a unique action executed by one of four body extremities (action-related pseudowords, APWs), and four were not linked to any motor response (non-action-related pseudowords, NPWs).

The first syllable (C1V1) was identical across all pseudowords and was pronounced as “hi” ([xʲˈi]). The third phoneme (C2) and the final vowel (V2) were balanced across APWs and NPWs so that acoustic and phonetic features matched between conditions. The third phoneme (C2) was one of four consonants—“ch” 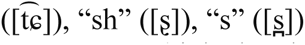, or “k” ([k])—and indicated which extremity the participant should prepare to use (right hand, left hand, right foot, left foot). The fourth phoneme (V2) was either vowel “a” ([ə]) or “u” ([ʊ]), signaling whether to perform a movement or withhold it. The resulting eight unique phonemic combinations were counterbalanced between the participants in such a way that each C2 phoneme signified every extremity for the equal proportion of subjects and each V2 phoneme encountered with the same probability in APW and NPW stimuli (see an example of mappings between pseudoword and response extremities in Table 1). Such an approach allowed us to create four counterbalancing groups in which acoustic properties of stimuli were matched with respect to APW and NPW status and left/right half of the body. Recognition of each pseudoword depended on the fourth phoneme; the onset of this phoneme is referred to as the word-form uniqueness point (UP).

**Table 1.** An example of an associative rule used in one of the four counterbalancing groups. Across groups, both the mappings between pseudowords and response extremities and the assignment of final vowels to action-related versus non-action-related pseudowords were counterbalanced.

| Action-related pseudowords |  |  | Non-action-related pseudowords |  |  |
| Pseudoword | Pronunciation | Assigned movement | Pseudoword | Pronunciation | Assigned movement |
|---|---|---|---|---|---|
| hivu | [ xʲˈivʊ ] | right hand | hiva | [ xʲˈivə ] | none |
| hicha | [ xʲˈit͡ɕə ] | left hand | hichu | [ xʲˈit͡ɕʊ ] | none |
| hisa | [ xʲˈis̪ə ] | right foot | hisu | [ xʲˈis̪ʊ ] | none |
| hishu | [ xʲˈiʂʊ ] | left foot | hisha | [ xʲˈiʂə ] | none |

All stimuli were recorded digitally (PCM, 32-bit, 22050 Hz, mono, 352 kbps) by a female native Russian speaker in a sound-attenuated booth. The eight pseudowords were produced by cross-splicing recordings: a single C1V1 variant, four C2 variants, and two V2 variants were combined. The first vowel “I” was stressed in all items. Amplitudes were normalized to the maximal power at the stressed vowel. Cross-splicing and normalization were performed in Adobe Audition CS6.5. All pseudowords were 470 ms long, with the word-form UP occurring at 345 ms after stimulus onset (see pseudowords profiles on Fig.1c). Time in all analyses presented relative to the UP, which was set to 0 ms.

Two non-speech sounds were used as feedback (positive and negative), each 400 ms long. They differed in spectral content: positive feedback was approximately 400–800 Hz with a rising spectral maximum, while negative feedback was approximately 65–100 Hz with a falling spectral maximum. Hand responses were recorded with hand-held buttons (package 932, CurrentDesigns, Philadelphia, PA, USA) pressed by thumbs; foot responses were recorded with custom-made pedals that were pressed with the feet. Movement amplitudes were kept short (<1 cm for buttons; <3 cm for pedals) to minimize muscle artifacts. Buttons and pedals operated by interrupting a laser beam delivered via fiber optic cables.

### Experimental design and Procedure

The experiment was recorded during two consecutive days. Day 1 consisted of four sessions presented in the same fixed order for all participants: (I) passive listening before learning, (II) active learning when an initial acquisition of associative rules took place, (III) active performance of the task according to the acquired associative rules, and (IV) passive listening after learning (Fig. 1a). The entire experiment lasted about 2 hours. The sequence of sessions during Day 2 was: (I) passive listening after night sleep, (II) active performance, (III) passive listening after additional retrieval. Only sessions with passive listening were analyzed in this paper, hereafter denoted as: *block 1* (before learning, Day 1), *block 2* (after learning and active performance, Day 1), *block 3* (after night sleep, Day 2), and *block 4* (after active performance, Day 2). Throughout the experiment participants sat comfortably in the MEG system inside an electromagnetically and acoustically shielded room. The experiment was run using Presentation 14.4 software (Neurobehavioral Systems, Inc., Albany, CA, USA).

**Fig. 1.**
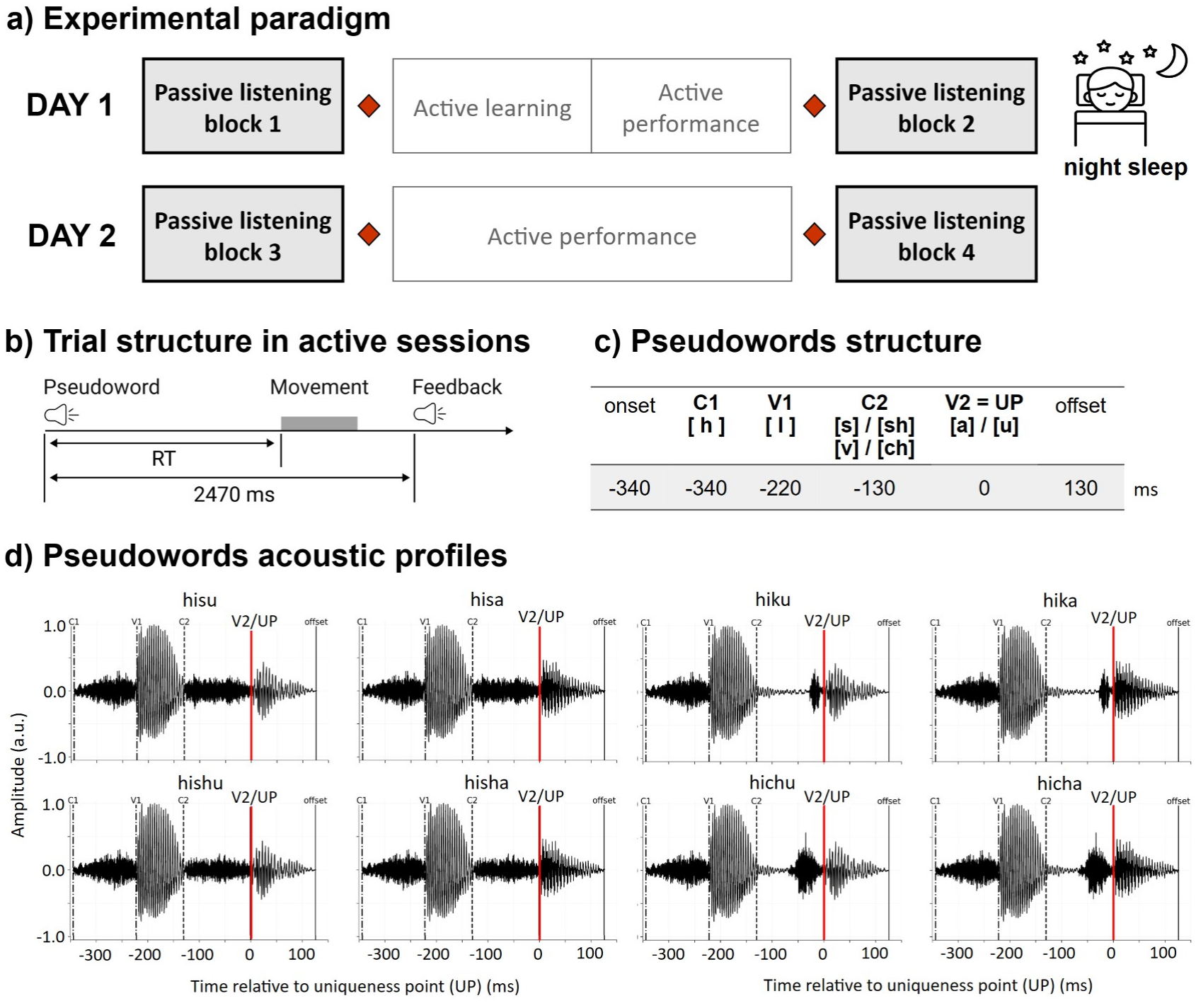
Experimental procedure and stimuli used. (a) Experimental paradigm. Only the passive blocks were analyzed in the present study. The experiment was conducted on two consecutive days. (b) Trial structure in the active learning and active performance sessions. (c) Pseudowords structure. All stimuli were two-syllable pseudowords of equal duration with the structure C1V1C2V2. The first syllable, C1V1 (“hi” [xjˈi]), was identical across all items. The consonants ‘ch’ [tɕ], ‘sh’ [ʂ], ‘s’ [ṣ], and ‘k’ [k] specified the extremity associated with the response set (right hand, left hand, right foot, or left foot). The final phoneme V2, the vowel ‘a’ [ə] or ‘u’ [ʊ], determined whether to make a movement, making a stimulus uniquely identifiable. The V2 onset, which is defined here as the uniqueness point (UP), corresponds to zero on time axis in the following graphs. (d) Pseudowords acoustic profiles.

Pseudowords were presented binaurally through plastic ear tubes in a quasi-random interleaved order at 60 dB SPL. In each passive block, the mean interstimulus interval (ISI) was 1750 ms, jittered uniformly between 1500 and 2000 ms in 1-ms steps (Fig. 1b). Each passive block contained 400 stimuli (each of the eight pseudowords was presented 50 times) and lasted approximately 30 minutes. To discourage attention to the sounds, participants watched a silent movie of their choice projected on the screen (Benq XL2420T, 24’’, 1920 x 1080 resolution, 120 Hz) positioned at eye-level 2 m away. The length of each passive block ranged between 12-15 minutes.

After the first passive block, participants were instructed that in the subsequent active learning session they should discover the unique mapping between each of the eight pseudowords and movements of their own body parts. On each trial, they either executed one of four possible movements or withheld a response, and then received positive or negative auditory feedback indicating whether their action was correct. No additional instructions were provided; the task required exploring different cue–action pairings and adopting those that produced positive feedback, consistent with operant learning principles (Neuringer, 2002).

Every pseudoword was followed by feedback: positive feedback was delivered when participants followed task rules (i.e., executed the correct movement for an APW or withheld a response for an NPW), and negative feedback followed three error types: (i) omission of a response to an APW, (ii) a response to an APW with the wrong extremity, and (iii) any response to an NPW. Feedback was presented 2000 ms after pseudoword offset (Fig. 1a). The interval from feedback end to the next pseudoword onset was, on average, 2250 ms, jittered between 2000 and 2500 ms in 1-ms steps.

The active learning session was terminated when a participant met a predefined learning criterion or when 480 trials had been presented, whichever occurred first. The learning criterion required at least 5 correct responses out of 6 consecutive presentations for each of the eight pseudowords. To ensure that even the fastest learners had sufficient number of trials for the analyses, we set a minimal number of presented stimuli to 100, irrespective whether the learning criterion was achieved or not. The resulting number of trials in the learning session varied widely across participants, with 202.6±60.3 stimuli being presented, on average.

In the active performance session, the participants repeated the same task. The only difference was that this block had a fixed length of 320 trials, with each pseudoword presented 40 times. For the comfort of the participants, the performance sessions were split into two parts of 160 trials each, with a short break between them. On average, the active learning and performance sessions together lasted about 30 minutes (Fig. 1a). The passive block 2 followed the active performance session.

At the beginning of Day 2, the participants were asked to write down the pseudowords and their meaning in a free recall task. No additional cues were given. After that, the MEG session began which consisted of the passive block 3, the active performance session, and the passive block 4. The passive blocks and the active performance session on Day 2 were identical to the sessions on Day 1.

### Behavioral analysis

Behavioral performance during the active sessions was quantified as: (i) the number of correct responses combining correct movements for APWs and correct withholding for NPWs; and (ii) the mean response latency for correct APW trials. These measures were computed separately for each active session. The individual data were subjected to rmANOVA. Sphericity was evaluated with Mauchly’s test, and Greenhouse-Geisser-adjusted degrees of freedom and p-values were reported whenever the assumption was violated. Post-hoc pair-wise comparisons were performed using paired t-tests with Benjamini-Hochberg correction for multiple comparisons. To characterize learning dynamics in the active sessions, we plotted the proportion of participants who produced a correct response at each consecutive trial (separately for each session).

### MEG and MRI acquisition

MEG recordings were obtained in a magnetically shielded room (AK3b, Vacuumschmelze GmbH, Germany) using a whole-head 306-channel dc-SQUID Neuromag VectorView system (Elekta Neuromag, Helsinki, Finland) comprising 204 planar gradiometers and 102 magnetometers. Signals were sampled at 1000 Hz, band-pass filtered online between 0.1 and 330 Hz, and stored for offline analysis.

Individual head shapes were digitized with a 3Space Isotrak II system (Polhemus Inc., Colchester, VT, USA) by recording the nasion, left and right preauricular fiducials, and 60–100 additional scalp points. Head position relative to the sensor array was continuously monitored using four head-position indicator (HPI) coils. Vertical and horizontal electrooculograms (EOG) were recorded using bipolar electrode pairs positioned above and below the left eye and at the outer canthi to monitor eye blinks and eye movements. To monitor cardiac activity, electrocardiogram (ECG) electrodes were positioned on the sternum and along the midaxillary line corresponding to ECG lead V6.

Structural T1-weighted MRI scans were acquired for 26 participants using a 1.5-T Philips Intera scanner (Philips Medical Systems, Best, The Netherlands). Anatomical preprocessing and cortical surface reconstruction were performed using FreeSurfer (version 4.3; Martinos Center for Biomedical Imaging, Charlestown, MA, USA; Fischl, 2012). Individual cortical surfaces were used to construct single-layer boundary element models (BEM) using the FreeSurfer watershed algorithm.

All further analyses of MEG data were restricted to the 26 participants for whom individual MRI data were available.

### Preprocessing of MEG data

Environmental and external magnetic interference were attenuated using the temporal signal-space separation (tSSS) algorithm (Taulu, Hari, 2009) implemented in MaxFilter (Elekta Neuromag). Data were then transformed to a standard head position (x = 0 mm; y = 0 mm; z = 45 mm). Static bad channels were excluded, a notch-filter was applied at 50 Hz and its harmonics up to 250 Hz (50, 100, 150, 200, and 250 Hz). Further preprocessing and data analysis procedures were implemented with MNE-python (Gramfort et al., 2013).

Ocular and cardiac artifacts were corrected using independent component analysis (ICA) implemented in MNE-Python. Components associated with EOG and ECG activity were identified automatically and subsequently inspected manually. Components exhibiting clear ocular or cardiac artifact-related signatures were excluded, and the MEG signals were reconstructed from the remaining components.

Raw MEG data were low-pass filtered at 40 Hz and segmented into 1200-ms epochs extending from 255 ms before to 945 ms after pseudoword onset. To identify epochs contaminated by muscle artifacts, a separate copy of the MEG data was high-pass filtered above 60 Hz, following the procedure used in previous studies (Razorenova et al., 2020; Pavlova et al., 2019; Stroganova et al., 2015). For each epoch, the mean absolute amplitude was calculated for each channel. Epochs with amplitudes exceeding five standard deviations above the across-channel mean in more than 25% of channels were marked for rejection. These epochs were then excluded from the original 40-Hz low-pass-filtered data used for ERF analysis. The remaining epochs were visually inspected for residual muscle artifacts. The mean number of epochs retained for analysis after muscle artifact rejection was comparable across stimulus types and passive blocks. For APWs and NPWs, respectively, the mean number (± SD) of epochs was 197 ± 5 and 198 ± 4 in block 1, 198 ± 4 and 195 ± 9 in block 2, 198 ± 2 and 198 ± 3 in block 3, and 197 ± 4 and 197 ± 4 in block 4.

After that step, time axis was aligned to UP, and epochs were averaged for each block and stimuli type independently, resulting in 1200ms ERFs (from -600 ms to 600 ms around UP) for APWs and NPWs in four passive blocks. The data were baseline-corrected using a prestimulus interval (-255, -25 ms relative to the pseudoword onset).

### MEG data processing and analysis

The overall analytical strategy followed the rationale of our previous study (Razorenova et al., 2020) and was designed to characterize two partially dissociable learning effects. Repeated reinforcement learning was expected to modify the perceptual processing of pseudoword phonological forms, irrespective of their association with actions. Accordingly, cortical changes common to APWs and NPWs were examined to characterize *familiarization* with repeatedly presented phonological word forms. In contrast, APWs were consistently associated with certain motor actions, whereas NPWs were not. Cortical changes specific to APWs, over and above those shared with NPWs, were therefore interpreted as reflecting the formation of action-related representations. Throughout this paper, we refer to this as the *action-association learning effect*, distinguishing it from familiarization with the phonological forms themselves.

#### Sensor selection and RMS computation

All sensor-level analyses were based on baseline-corrected root-mean-square (RMS) signals computed from planar gradiometers – within predefined, symmetrical left and right regions of interest (ROIs; Fig. 3a, central panel). The selection included sensors overlying the temporal cortex, to capture auditory cortical responses to acoustic pseudowords (Shtyrov et al., 2012; Garagnani et al., 2009), as well as central sensors overlying the sensorimotor cortex, given the established involvement of pericentral regions in action-word processing (e.g., Shtyrov et al., 2014; Klepp et al., 2019). The selected ROIs also corresponded to the sensor-level topography of the learning-related effects reported by Razorenova et al. (2020).

Signals from all 36 planar gradiometers within each ROI were combined in global RMS. RMS signals were computed separately for APWs and NPWs and for their average, as required for the analyses of action-association learning and familiarization, respectively.

#### Topographical maps

To complement the ROI analyses, whole-head topographies of RMS ERFs were computed for visualization purposes only. These maps illustrate the spatiotemporal distribution of familiarization and action-association effects across the entire sensor array and were not used for inferential analyses. For each condition, signals from individual planar gradiometer pairs were combined using RMS and averaged within predefined temporal windows. This approach yields polarity-independent measure, with maxima located approximately above the underlying cortical generators, thereby facilitating the anatomical interpretation of sensor-level effects (Hari & Salmelin, 2012).

The time windows were selected relative to the uniqueness point (UP), defined as the onset of the fourth phoneme (V2; 0 ms in Fig. 1d). Before the UP, four windows corresponding to successive phonemic segments were examined: baseline (−430 to −340 ms), C1 (−310 to −220 ms), V1 (−220 to −130 ms), and C2 (−110 to −20 ms). After the UP, six consecutive 50-ms windows were analyzed (20–70, 70–120, 120–170, 180–230, 230–280, and 300–350 ms), followed by two broader late windows (380–480 and 500–600 ms).

Each map displays the difference in mean RMS ERF amplitude between the pre-learning condition and relevant experimental blocks at every planar gradiometer pair (see Statistical analysis for the contrasts examined). To highlight the sensors showing the most reliable effects, one-sample t-tests were performed at each gradiometer pair using the window-averaged amplitude differences. For familiarization contrasts, false discovery rate (FDR) correction was applied separately for each map across all gradiometer pairs (with p < 0.01 threshold). For action-association contrasts, an uncorrected threshold of p < 0.05 was used. These thresholds served to highlight the spatial distribution of the effects and were not used to draw inferential conclusions about their topographical extent.

#### Source reconstruction and group-level morphing

Source estimates were computed from condition-averaged sensor-level ERFs separately for each relevant experimental condition. MEG data were co-registered with individual structural MRI scans, and forward solutions were computed using subject-specific BEMs and surface-based source spaces with 4,096 sources per hemisphere. Source reconstruction was performed using a distributed minimum-norm inverse solution with a loose orientation constraint of 0.4 and dynamic statistical parametric mapping (dSPM; Dale et al., 2000).

For each participant, a noise covariance matrix was estimated from the prestimulus baseline interval (−255 to −25 ms relative to pseudoword onset). To obtain a robust estimate of sensor noise, baseline data from all epochs were pooled across stimulus types and experimental blocks. The inverse operators were applied to condition-averaged ERFs using MNE-Python with default regularization (λ² = 1/9, corresponding to an assumed SNR of 3) and orientation pooling. Following source reconstruction, source estimates were baseline-corrected using the same prestimulus interval.

For group-level analyses, individual source estimates were morphed onto the FreeSurfer *fsaverage* template using surface-based spherical registration (Fischl et al., 1999), as implemented in MNE-Python (Gramfort et al., 2013). The morphed estimates were then resampled onto a common ico-5 cortical source space (10,242 vertices per hemisphere). All subsequent group-level source analyses were performed at the vertices of this common source space.

### Statistical analyses

#### Definition of learning effects and experimental contrasts

*Familiarization effect* was defined as changes in cortical responses resulting from repeated exposure to the same phonological forms during the learning procedure, irrespective of their acquired action association. Accordingly, RMS ERFs elicited by APWs and NPWs were averaged for each passive block:

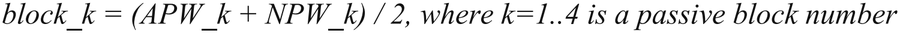

Three contrasts were calculated relative to passive block 1, which served as the pre-learning condition:

- *day1_end = block 2 − block 1*
- *day2_start = block 3 − block 1*
- *day2_end = block 4 − block 1*

These contrasts represented familiarization by the end of Day 1, changes retained after overnight sleep, and the cumulative effects of two days of learning and overnight sleep, respectively.

*Action-association learning effect* was defined as the difference in neural responses between APWs, which acquired a movement-related association, and NPWs, which lacked a unique movement association. For each passive block, the within-block APW–NPW contrast was calculated:

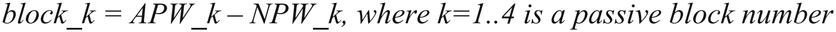

The learning-related changes in this difference were then quantified using three double-difference contrasts relative to the pre-learning passive block:

- *day1_end = block 2 − block 1*
- *day2_start = block 3 − block 1*
- *day2_end = block 4 − block 1*

The *day1_end* contrast captured changes in the APW–NPW difference following active learning on Day 1. The *day2_start* contrast reflected changes observed after overnight sleep, potentially associated with consolidation. The *day2_end* contrast represented the overall difference following two days of learning, including the overnight interval and additional active retrieval on Day 2.

#### Sensor-level statistical analysis

At the sensor level, both familiarization and action-association learning effects were assessed using one-sample t-tests at each time point across the entire epoch, separately for the left and right ROIs. The tests were performed on the time courses of the ROI-level global RMS signals, calculated across all planar gradiometer pairs within each ROI. For familiarization analyses, the signals represented the differences between the mean RMS responses in each post-learning passive block (blocks 2, 3, and 4) and the pre-learning block (block 1), yielding the *day1_end*, *day2_start*, and *day2_end* contrasts. For action-association analyses, the signals represented double differences: for each block, the within-block APW–NPW difference was calculated, and the corresponding difference in block 1 was subtracted from those in blocks 2, 3, and 4, yielding the same three contrasts.

Multiple comparisons across time points were controlled using threshold-free cluster enhancement (TFCE; Smith & Nichols, 2009). TFCE enhances signals by combining the statistical strength of each time point with the temporal extent of the surrounding signal across a range of thresholds, without requiring a predefined cluster-forming threshold. The TFCE parameters were kept constant across all time-series analyses (E = 0.3, K = 1.0, governing the extent and height dependence of the enhancement, respectively). Statistical significance was assessed using a permutation-derived null distribution based on 1,000 permutations, with the significance criterion set at p < 0.05.

To assess whether familiarization effects increased in magnitude over the second day of learning and whether their magnitude differed between hemispheres, a repeated-measures ANOVA (rmANOVA) was performed on the mean amplitude of the ROI-level global RMS signals within the 50–500 ms interval. This interval was selected because significant effects were identified in both the *day1_end* and *day2_end* contrasts in both ROIs. The rmANOVA included two within-subject factors: the experimental day (*day1_end* versus *day2_end*) and the hemisphere (left versus right ROI).

#### Source-level statistical analyses

Source-level *familiarization effects* were examined using the same three contrasts as in the sensor-space analyses. For each participant, source estimates were averaged over the 50–500 ms post-stimulus interval. This interval corresponded to the time window in which significant learning-related differences were identified at the sensor level using TFCE in both the *day1_end* and *day2_end* contrasts across the two ROIs. At each vertex, the resulting source estimates for each contrast were tested against zero using one-sample t-tests, using an uncorrected significance threshold of p < 0.05.

Source-level *action-association effects* were examined using the *day2_end* double-difference contrast. For each participant, source estimates were averaged within the time windows identified as significant in the corresponding sensor-level analysis in the left ROI. At each vertex, these estimates were tested against zero using one-sample t-tests (p < 0.05, uncorrected). Because the sensor-level action-association effect was left-lateralized, source-level analyses were restricted to the left hemisphere. The resulting statistical maps were used to identify the largest significant clusters within each time window. Anatomical labels were assigned using the Human Connectome Project Multi-Modal Parcellation (HCP-MMP1.0) atlas (Glasser et al., 2016).

To examine the temporal evolution of source activity within the selected cortical clusters, cluster-level time courses were extracted and tested against zero using one-sample t-tests at each time point, with TFCE correction for multiple comparisons. The TFCE parameters were identical to those used in the sensor-level time-series analyses (E = 0.3, K = 1.0). Statistical significance was assessed using 1,000 permutations, with a permutation-derived significance threshold of p < 0.05.

## RESULTS

### Behavioral results

All 28 participants successfully acquired the associative rules linking the eight pseudowords to specific movements of the extremities or to withholding a movement. The mean number of trials (± SD) required to reach the learning criterion was 198.9 ± 62.3. The percentage of erroneous responses decreased significantly between the learning and performance sessions (F(2, 54) = 414.53, p < 0.0001, η^2^=0.91), from an overall mean of 33.6 ± 8.4% during active learning to only 1.0 ± 0.81% during the subsequent performance (t(27) = 20.53, p < 0.0001). Errors were rare at the performance session on Day 2 (0.71 ± 0.86%), and the error rate did not differ between the Day 1 and Day 2 performance sessions (t(27) = 1.40, p = 0.17). Thus, behavioral performance remained highly accurate after overnight sleep. Note, that the error rate was minimal even in the earliest trials on Day 2 (Fig. 2a, blue line).

**Fig. 2.**
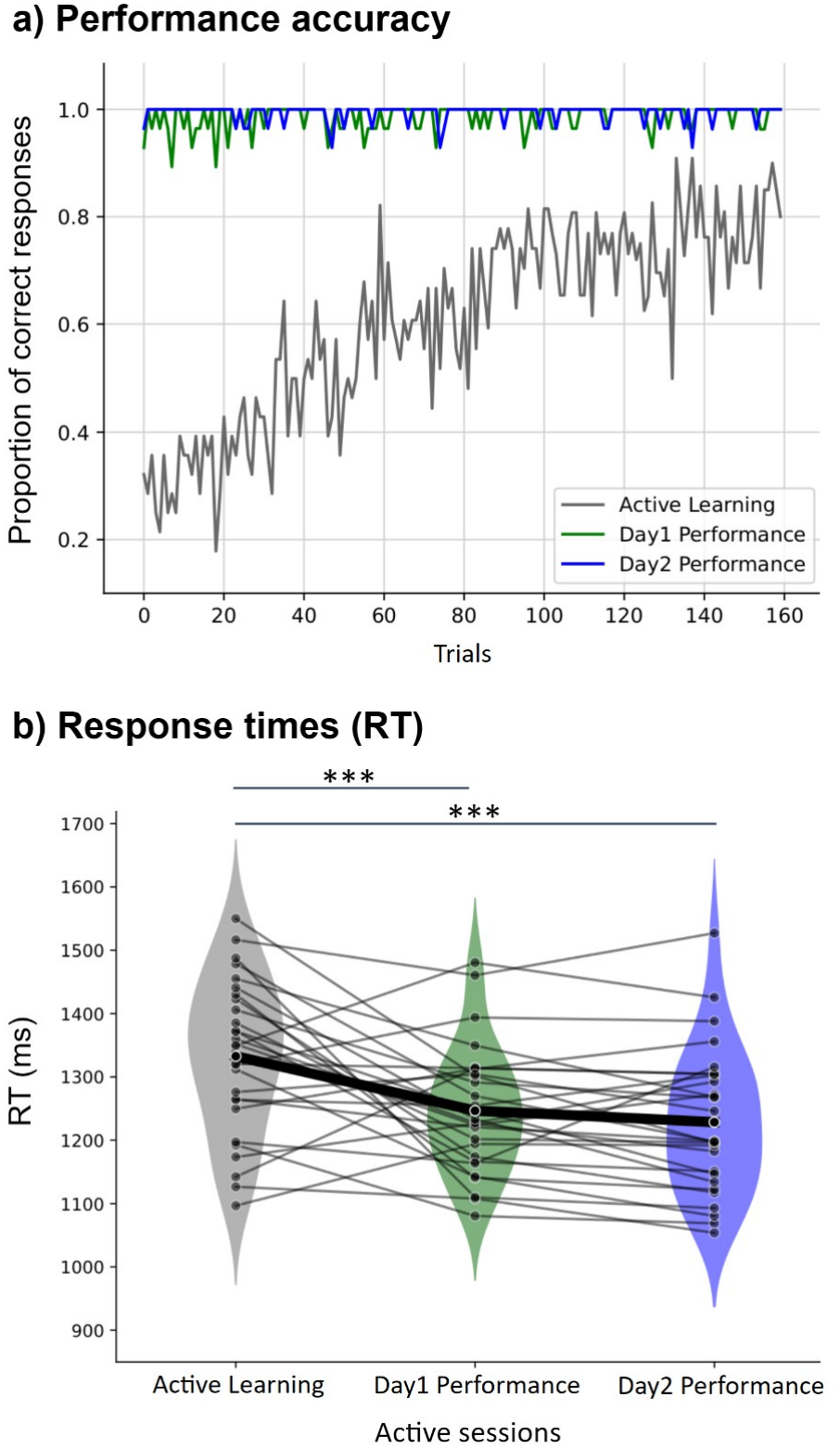
Behavioral dynamics of association-rule learning. (a) Proportion of correct responses across the first 160 trials of the active learning session (grey) and during the active performance sessions on Days 1 and 2 (green and blue, respectively). (b) Violin plots showing response times (RTs) across the active learning and active performance sessions. Thin grey lines connect individual participants’ data points, and the thick black line indicates the mean RT. Asterisks indicate significant post-hoc differences (p < 0.001).

This behavioral stability was also evident in the free-recall task administered at the beginning of Day 2, before any reminders were provided. Only two of the 28 participants failed to correctly name the stimuli and their associated movement/no-movement responses; the remaining participants correctly recalled an average of 7.04 ± 1.22 of the eight pseudowords with their corresponding associations.

Similarly, response times (RTs) decreased significantly across the learning session (F(1,18, 31,86) = 10.93, p = 0.0014, η^2^=0.14). Response latencies dropped from the active learning to the subsequent active performance on Day 1 (1.33 ± 0.12 s vs. 1.25 ± 0.10 s, t(27) = 3.35, p = 0.0004), but did not differ between the Day 1 and Day 2 performance sessions (1.25 ± 0.10 s vs. 1.23 ± 0.11 s, t(27) = 1.64, p = 0.11).

Taken together, the behavioral results indicate that the operant learning procedure enabled participants to discover the pseudoword–movement associative rules and reach a highly accurate, stable level of performance by the end of Day 1. This level of performance was fully retained across the intervening period of overnight sleep, with no significant changes in either error rate or RTs between the Day 1 and Day 2 performance sessions.

### MEG results

#### General ERF response waveform

Fig. 3a shows the time courses of the event-related field (ERF) amplitude evoked by passive presentation of the auditory pseudowords. The root-mean-square (RMS) signal, computed from planar gradiometers within the left- and right-hemispheric regions of interest (ROIs), is shown for the four passive blocks across the two experimental days. For this analysis, action-related pseudowords (APWs) and non-action-related pseudowords (NPWs) were pooled.

**Fig. 3.**
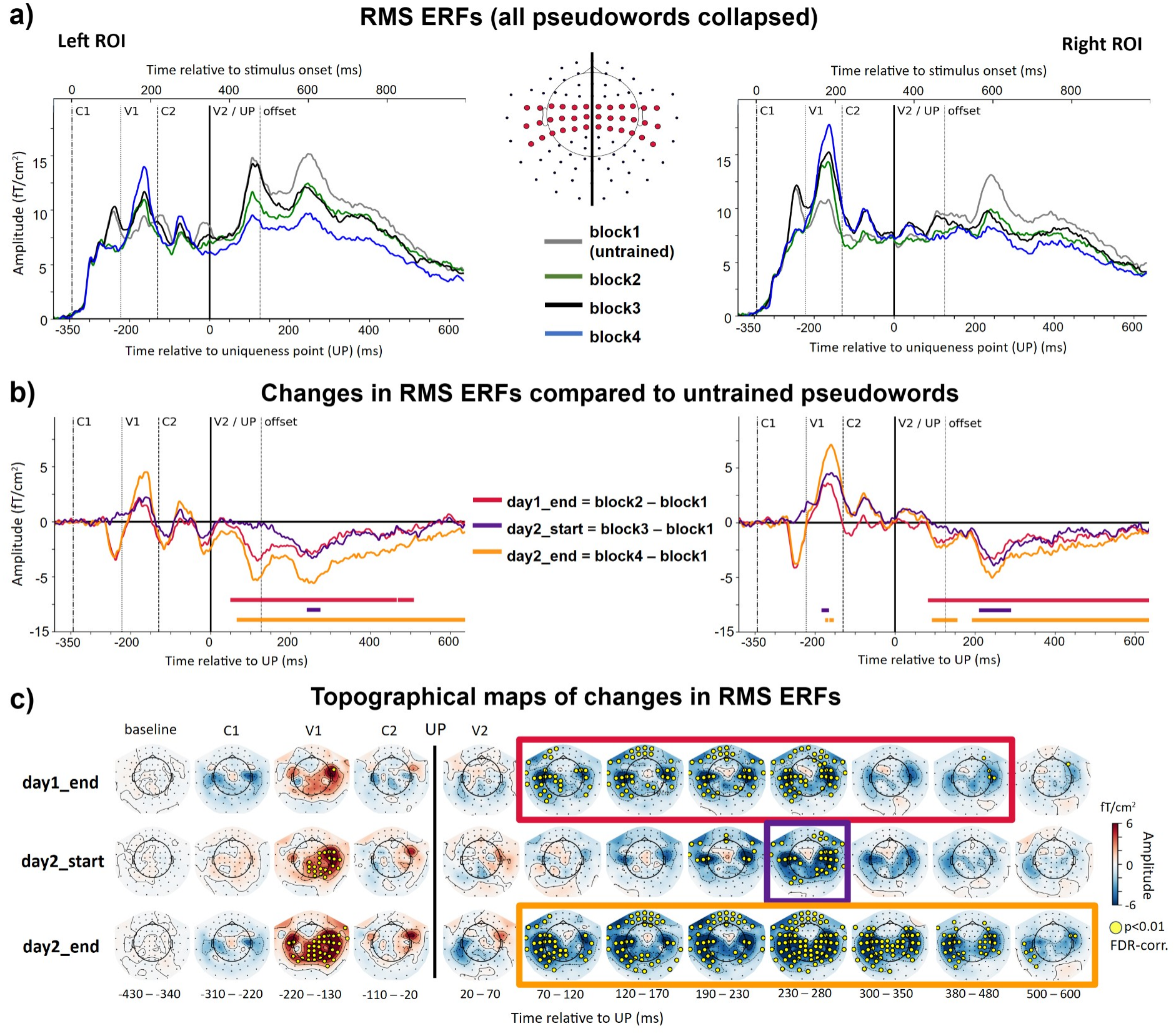
Familiarization effects at the sensor level. (a) Root mean square (RMS) amplitudes of event-related fields (ERFs) within the left and right regions of interest (ROIs). The central panel shows the sensors included in the symmetrical ROIs. Time courses represent baseline-corrected RMS amplitude of ERFs elicited during passive blocks 1–4, with responses to APWs and NPWs pooled together. Vertical lines indicate the successive phonemic segments of the pseudowords: first consonant (C1), first vowel (V1), second consonant (C2), and second vowel (V2). The onset of V2 was defined as the uniqueness point (UP), at which each pseudoword became distinguishable from its competitors. The two x-axes indicate time relative to the pseudoword onset (top) and to the UP (bottom). (b) Differential RMS ERFs showing changes relative to the pre-learning passive block (block 1). Time courses represent differences in RMS amplitudes between corresponding post-learning and pre-learning blocks. Horizontal bars below the time courses indicate intervals with significant effects (TFCE-corrected p < 0.05), with bar colors corresponding to the respective contrasts. (c) A sequence of whole-head topographical maps shows RMS amplitude differences at individual planar gradiometer pairs, averaged within the time intervals indicated below each map. Sensors marked with yellow circles showed the most reliable familiarization effects (FDR-corrected p < 0.01). Colored boxes indicate the TFCE-significant intervals shown in the bottom row of panel (B): day1_end – red, day2_start – violet, day2_end – orange.

As illustrated in Fig. 3a, the ERFs RMS waveform recorded during passive block 1 closely resembled those reported previously for passively presented speech (e.g., Miettinen et al., 2010) and acoustically similar non-native speech stimuli (Gansonre et al., 2018). Following stimulus onset, the pseudowords elicited a sequence of bilateral transient auditory responses, with peaks occurring at latencies corresponding approximately to the conventional P50m, N100m, and P200m components, together forming the well-established P1m–N1m–P2m complex. These obligatory auditory responses were followed by two broader response maxima occurring approximately 400 –600 ms after stimulus onset, with a noticeable left-hemispheric predominance. Their latency falls within the range commonly associated with higher-order lexical-semantic processing of spoken words (Kutas & Federmeier, 2011).

Because the present study focused on learning-related changes associated with word recognition and the retrieval of newly acquired action associations, the critical temporal reference was not stimulus onset but the *uniqueness point (UP)*—the onset of the final vowel (V2 in Fig. 3), at which each pseudoword became distinguishable from all their competitors and could therefore be uniquely identified. Accordingly, all subsequent analyses and figures are aligned to the UP (taken as 0 ms). Importantly, the initial syllable (*hi*; C1 and V1 in the figures) was identical across all eight pseudowords. Consequently, the early P1m–N1m–P2m complex primarily reflected auditory processing of the shared acoustic input rather than recognition of individual word forms. Although the amplitudes of these early components also changed across experimental blocks (reaching significance for the P200m component), these effects were outside the scope of the present study, which focused on learning-related cortical responses emerging after the UP.

#### Familiarization effect

Consistent with our previous findings (Razorenova et al., 2020) and related reports (Marinkovic et al., 2003), repeated active retrieval of the same eight pseudowords during trial-and-error learning produced pronounced attenuation of post-UP ERF responses during subsequent passive presentation (block 2) relative to their initial presentation before learning (block 1).

By the end of Day 1, significant familiarization-related attenuation was observed from approximately 50 to 510 ms after the UP in the left ROI and from 70 to 650 ms in the right ROI (TFCE-corrected p < 0.05; Fig. 3b). The corresponding sequence of topographical maps (Fig. 3c) showed that attenuation was most pronounced over bilateral temporal sensors, while also extending over frontal sensors.

Following overnight sleep, the attenuation was markedly reduced. In the comparison of block 3 with block 1 (*day2_start*), significant effects were restricted to relatively narrow intervals, approximately 230–280 ms in the left ROI and 210–290 ms in the right ROI. No significant differences were detected over the remaining post-UP interval (Fig. 3b). The corresponding topographical maps (Fig. 3c) illustrated this temporal restriction of the attenuation effect. Thus, after overnight sleep, the responses had largely returned towards their pre-learning level.

Following the second day of active retrieval (*day2_end* contrast), familiarization-related attenuation re-emerged and became more temporally extended. Relative to block 1, significant attenuation was observed from approximately 60 ms after the UP in the left ROI and 80 ms in the right ROI, persisting to the end of the analyzed epoch (Fig. 3b). The sequence of topographical maps (Fig. 3c) showed that attenuation was distributed over temporal, frontal, and central sensors.

To determine whether attenuation was greater after the second than after the first day of learning, we compared the *day1_end* and *day2_end* effects within the 50–500 ms post-UP interval. This interval was selected because it comprised significant familiarization effects in both contrasts and both ROIs. For each participant, mean RMS differences were calculated within this interval separately for each contrast and ROI. A two-way repeated-measures ANOVA, with the experimental day (*day1_end* versus *day2_end*) and hemisphere (*left* versus *right* ROI) as within-subject factors, revealed a significant main effect of the experimental day (F(1, 25) = 9.23, p = 0.0055, partial η² = 0.270), indicating greater ERF attenuation at the end of the second day. The main effect of the hemisphere was not significant (F(1, 25) = 3.51, p = 0.073, partial η² = 0.123), although attenuation was numerically greater in the left hemisphere. The significant day × hemisphere interaction (F(1, 25) = 4.97, p = 0.035, partial η² = 0.166) indicated the additional attenuation from Day 1 to Day 2 was greater in the left than in the right hemisphere.

We next identified the cortical regions contributing to the familiarization effect observed at the sensor level. Source localization was performed over the common 50–500 ms post-UP interval, in which significant ERF attenuation was observed for both the *day1_end* and *day2_end* contrasts. In both contrasts, significant attenuation was distributed across the perisylvian region, posterior insula, and the lateral temporal cortex bilaterally, as well as in the left occipito-temporal cortex (Fig. 4a). The spatial maxima of the effect were localized to the early auditory cortex (see Table 2 for MNI coordinates of the vertices with the largest between-conditions difference).

**Fig. 4.**
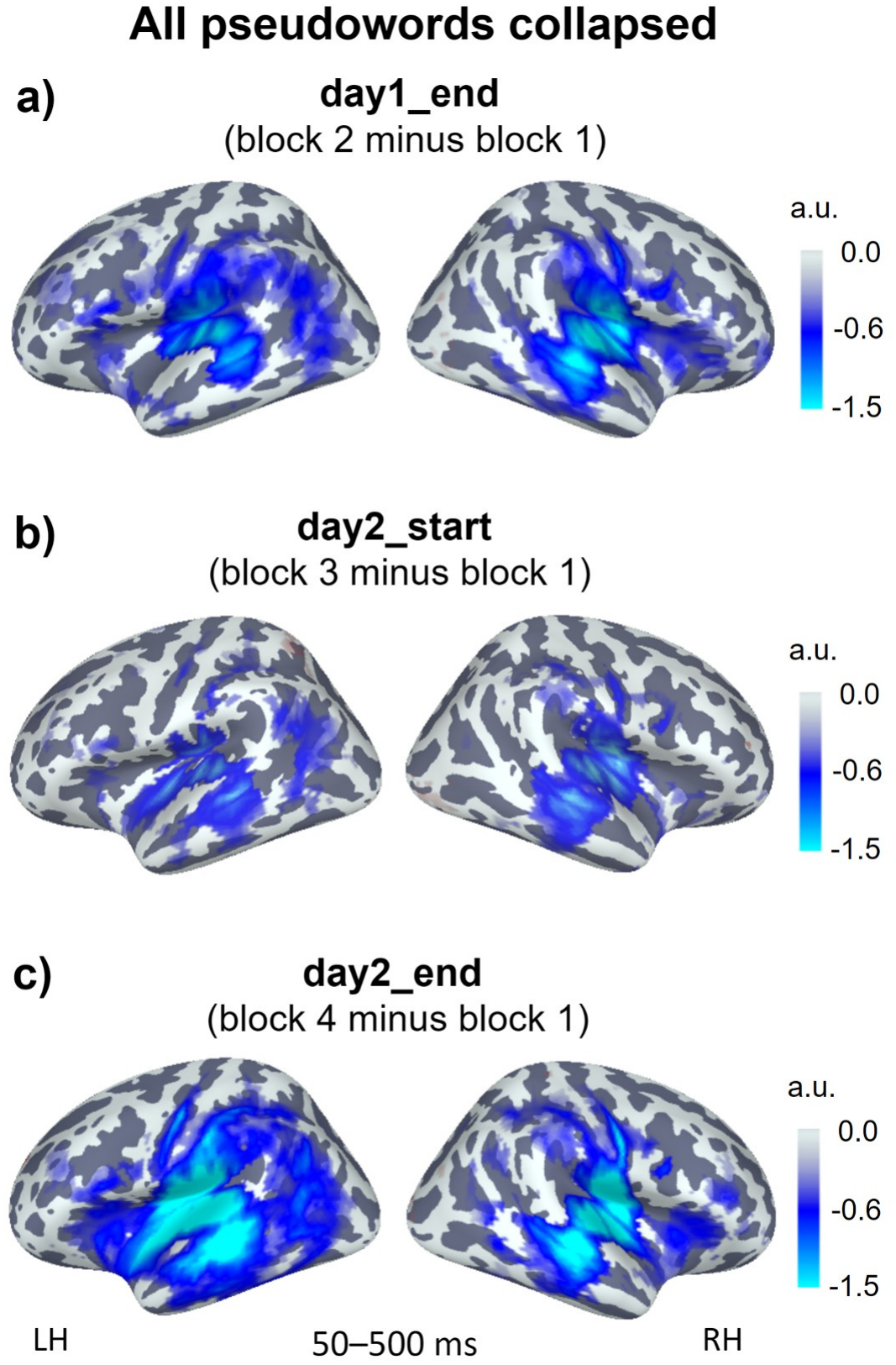
Source-level reconstruction of familiarization effects. Statistically masked group-averaged source activity for familiarization contrasts, with responses to action-related and non-action-related pseudowords pooled together within each passive block: (a) day1_end (block 2 minus block 1); (b) day2_start (block 3 minus block 1); (c) day2_end (block 4 minus block 1). The cortical maps show differences in source activity between the corresponding blocks, averaged over the common 50–500 ms post-UP interval, selected based on the TFCE-corrected sensor-level effects in the day1_end and day2_end contrasts. Only vertices showing significant between-block differences are displayed (*p* < 0.05, uncorrected). Color scales indicate the magnitude of source-activity differences in arbitrary units (a.u.); negative values indicate reduced activity relative to the pre-learning block 1. LH, left hemisphere; RH, right hemisphere.

**Table 2.** MNI coordinates of the vertices with the largest familiarization effect in each contrast. Cortical regions are assigned based on the HCP-MMP1.0 atlas (Glasser et al., 2016).

| Contrast | Time window | MNI coordinates |  |  | Region |
|---|---|---|---|---|---|
| day1_end<br>(block2 - block1) | 50-500 ms | 53.6 | -19.2 | 2.7 | The right lateral belt of early auditory cortex |
| day2_start<br>(block3 - block1) | 50-500 ms | 46.1 | -21.1 | 7.4 | The right auditory core |
| day2_end<br>(block4 - block1) | 50-500 ms | -45.7 | -24.1 | 8.1 | The left auditory core |

To characterize the cortical distribution of the familiarization effect following the overnight sleep, we also reconstructed the cortical sources for the *day2_start* contrast within the same 50–500 ms interval used for the *day1_end* and *day2_end* contrasts. Although the familiarization effect was markedly reduced after the overnight sleep, its source distribution largely overlapped with that observed in the *day1_end* and *day2_end* contrasts (Fig. 4b), encompassing bilateral perisylvian and lateral temporal regions.

Overall, the source-level findings paralleled the sensor-level results, revealing a nonlinear trajectory of the learning-related attenuation across the two-day experiment: attenuation in the perisylvian and lateral temporal cortex was robust after the first day of learning, markedly reduced after overnight sleep, and re-established following further active retrieval on the second day. The greater attenuation at *day2_end* than at *day1_end* indicates that the familiarization effect was strengthened by the post-sleep retrieval.

#### Action-association learning effects

To determine whether neural responses to action-related pseudowords (APWs) and non-action pseudowords (NPWs) diverged as a result of learning, we first calculated the APW–NPW difference RMS ERF waveform for the left and right ROI separately for each passive block (Fig. 5a). Although the two stimulus sets were carefully balanced for their phonological characteristics (see Methods), residual stimulus-specific differences could not be entirely excluded. Therefore, to isolate learning-related changes from pre-existing differences between the stimulus sets, we calculated double-difference waveforms by subtracting the pre-learning APW–NPW difference (block 1) from the corresponding differences in each subsequent block (Fig. 5b).

**Fig. 5.**
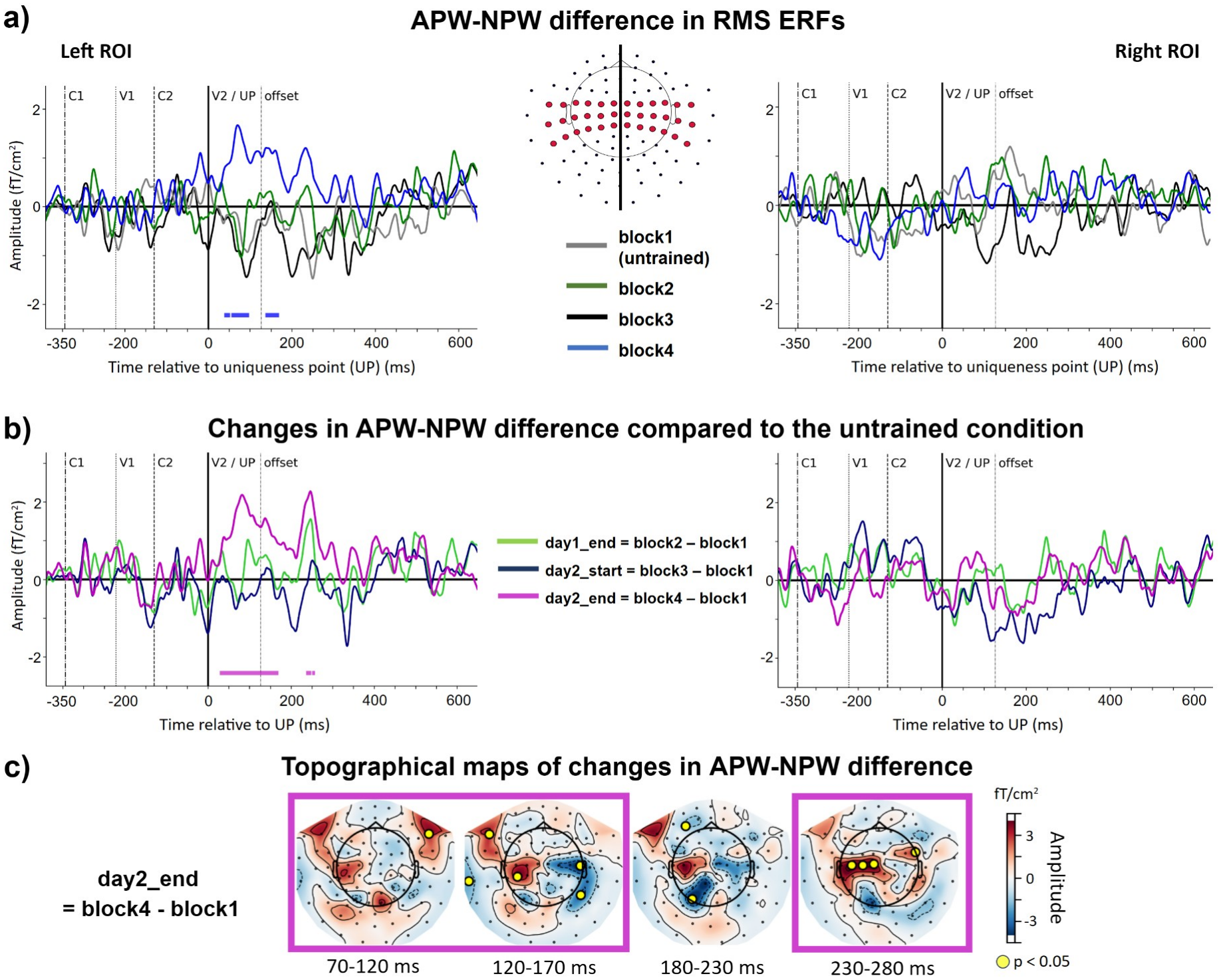
Action-association learning effects at the sensor level. (a) Root mean square (RMS) amplitudes of event-related fields (ERFs) for action-related (APW) and non-action-related (NPW) pseudowords, expressed as within-block APW–NPW differences, in the left and right regions of interest (ROIs). The central panel shows the sensors included in the symmetrical ROIs. Time courses are shown separately for passive blocks 1–4. Vertical lines indicate the successive phonemic segments of the pseudowords: first consonant (C1), first vowel (V1), second consonant (C2), and second vowel (V2). The onset of V2 corresponds to the uniqueness point (UP), at which each pseudoword becomes distinguishable from its competitors. Horizontal bars indicate time intervals in which the APW–NPW difference was significant after TFCE correction for multiple comparisons (p < 0.05), with bar colors corresponding to the respective blocks. (b) Learning-related changes in the APW–NPW difference, calculated by subtracting the pre-learning difference (block 1) from the corresponding within-block differences in blocks 2, 3, and 4. The resulting double-difference waveforms are shown for the day1_end (block 2 minus block 1; green), day2_start (block 3 minus block 1; blue), and day2_end (block 4 minus block 1; magenta) contrasts. Horizontal bars indicate intervals in which the double difference was significant after TFCE correction (p < 0.05), with bar colors corresponding to the respective contrasts. Significant effects were detected only in the day2_end contrast, in the left ROI. (c) Topographical maps showing the distribution of the day2_end learning-related effect across combined planar gradiometer pairs. Maps represent the APW–NPW double difference averaged within the time windows indicated below each map. Violet boxes highlight the time windows corresponding to the two distinct temporal intervals of significant effects identified in the ROI analysis. Yellow circles mark sensors showing significant effects (p < 0.05, uncorr.). The color scale indicates the amplitude of the double difference (fT/cm²).

A significant learning-related APW–NPW difference was observed only in the left ROI. The effect emerged by the end of the second day of training (*day2_end*) in two temporally distinct intervals: 30–170 ms and 230–260 ms after UP (TFCE-corrected p < 0.05) (Fig. 5b). In both intervals, the evoked response was stronger for APWs than for NPWs. As illustrated by the topographical maps (Fig. 5c), these differences were most prominent over left frontotemporal and left central sensors.

We next examined the cortical sources associated with the action-association learning effect identified in the *day2_end* contrast within the two temporally distinct intervals that survived TFCE correction at the sensor level (30–170 ms and 230–260 ms after the UP) (Fig. 5b). Because statistically significant APW–NPW differences at the sensor level were observed only in the left ROI, source analysis was restricted to the left hemisphere. Following recommendations for robust MEG research (Gross et al., 2013), we focused on the largest spatial cluster identified within each time window.

In the first time window (30–170 ms), the largest cluster encompassed the anterior portions of the superior and middle temporal gyri (Fig. 6a), corresponding to auditory association and lateral temporal cortical areas in the HCP-MMP1.0 atlas (Glasser et al., 2016). The significant vertices within this cluster were largely located in the conventionally defined anterior temporal lobe (ATL), a region implicated in conceptual processing (Rice et al., 2015).

**Fig. 6.**
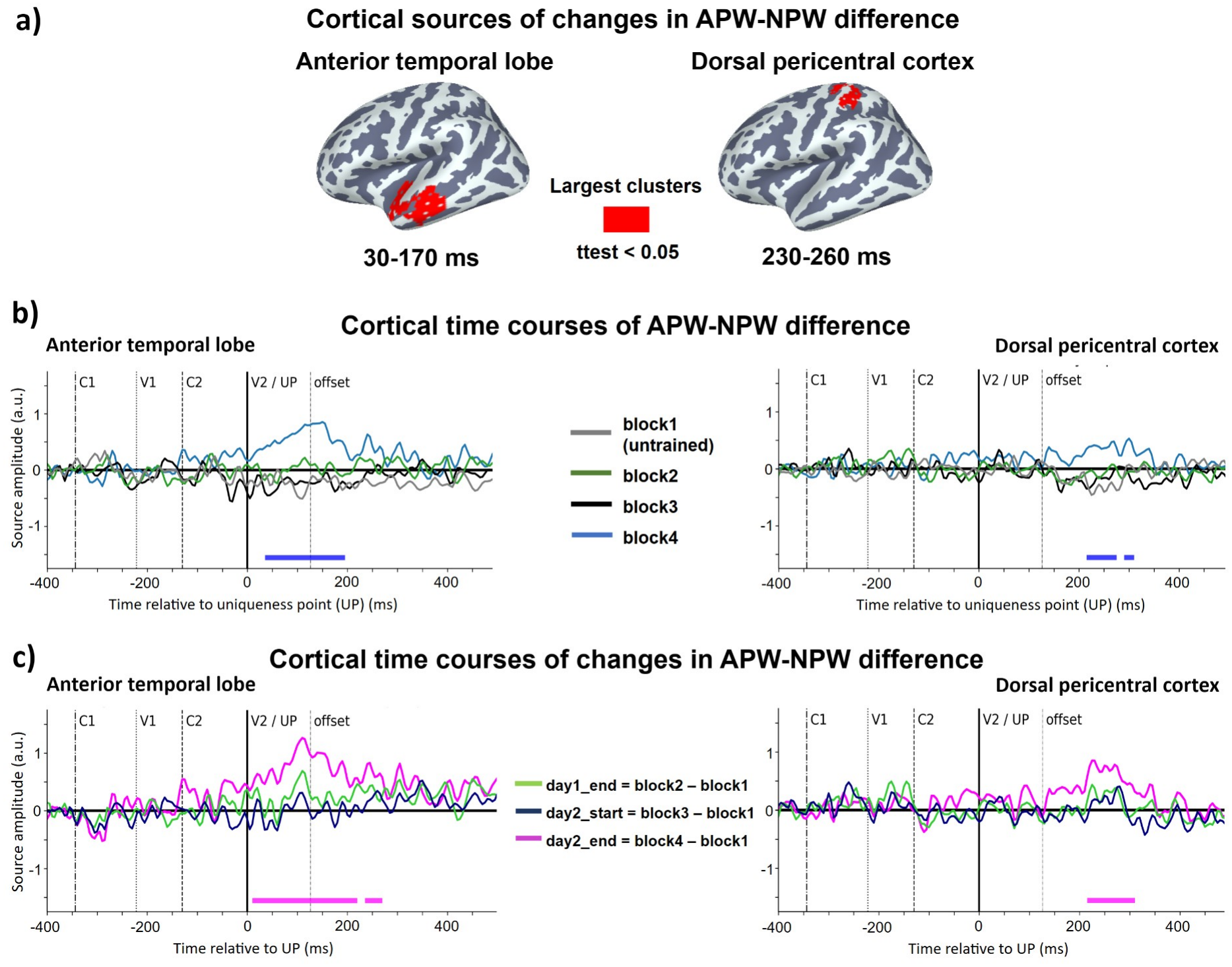
Source-level action-association learning effects. (a) Largest cortical clusters identified in the left hemisphere for the action-association effect within the two time windows showing significant sensor-level effects in the day2_end contrast (30–170 ms and 230–260 ms after the UP). Red areas indicate vertices showing significant APW–NPW differences in the day2_end contrast (p < 0.05, uncorrected). The clusters are located in the anterior temporal lobe and dorsal pericentral cortex, respectively. (b) Reconstructed source time courses averaged across vertices within each cluster, shown separately for the anterior temporal and dorsal pericentral (right panel) cortices. Time courses represent within-block APW–NPW differences for each passive block. Horizontal bars indicate intervals in which the source activity differed significantly from zero after TFCE correction for multiple comparisons (*p* < 0.05), with bar color corresponding to the respective blocks. (c) Reconstructed source time courses representing learning-related changes in the APW–NPW difference, calculated by subtracting the pre-learning APW–NPW difference in block 1 from the corresponding difference in each subsequent block. Horizontal bars indicate intervals surviving TFCE correction for multiple comparisons (*p* < 0.05), with bar colors corresponding to the respective contrasts. Significant effects were detected only in the day2_end contrast.

In the second window (230–260 ms), the largest cluster was located in the dorsal pericentral cortex (Fig. 6a), encompassing somatosensory and motor areas (Glasser et al., 2016). The cluster was predominantly somatosensory: areas 1, 2, 3a, and 3b together accounted for the majority of significant vertices. Table 3 reports the MNI coordinates of the vertices showing the largest action-association effects within each cluster.

**Table 3.** MNI coordinates of the vertices with the largest action-association learning effect in day2_end contrast in two time windows. Cortical regions are assigned based on the HCP-MMP1.0 atlas (Glasser et al., 2016).

| Time window | MNI coordinates |  |  | Region |
|---|---|---|---|---|
| 30-170 ms | -53.9 | -26.4 | -12.9 | The left superior temporal sulcus |
| 230-260 ms | -34.8 | -36.1 | 49.4 | The left postcentral gyrus |

To further characterize the temporal evolution of activity in these regions, we reconstructed the APW–NPW difference time courses for both clusters across the entire epoch. Fig. 6b shows the within-block APW–NPW difference waveforms for each passive block, whereas Fig. 6c shows the corresponding learning-related changes, calculated by subtracting the APW–NPW difference in block 1 from that in each subsequent block. Each reconstructed time course was tested against zero at each time point, with TFCE correction for multiple comparisons.

The *day2_end* double-difference waveform revealed a temporally extended learning-related effect in the ATL cluster, spanning approximately 30–270 ms after the UP and thus encompassed both sensor-level intervals of interest. In contrast, the effect in the dorsal pericentral cluster was more temporally restricted, occurring primarily within the later interval (approximately 210–280 ms after the UP). Thus, although the learning-related response in the ATL cluster extended well beyond the earlier sensor-level interval, its temporal overlap with the effect in the dorsal pericentral cluster was only partial.

## DISCUSSION

In this MEG study, we examined how and when pseudoword–movement associations acquired through trial-and-error learning with feedback alter the evoked responses to passively presented pseudowords across two days of learning sessions separated by overnight sleep. Three main findings emerged. First, although behavioral indices of learning had already plateaued by the end of the first day and remained stable after the overnight sleep, cortical responses to the pseudowords continued to change during the second day, revealing further neural changes after behavioral mastery had been reached. Second, across the two-day training period, cortical responses to both action-related and non-action-related pseudowords (APWs and NPWs, correspondingly) showed protracted attenuation exclusively after the uniqueness point (UP), evident at both sensor and cortical levels. Third, only after the overnight sleep and additional repeated retrieval did the cortical responses to passively presented auditory pseudowords differentiate between APWs and NPWs, with stronger responses to APWs involving the left anterior temporal and somatosensory cortices.

We first consider the neural changes common to APWs and NPWs. Relative to the pre-learning period, both word types elicited a spatially widespread and temporally protracted reduction in evoked responses during the post-UP interval (Fig. 3 and 4). The UP marks the first phoneme at which each pseudoword could be uniquely distinguished from the other learned pseudowords. At first glance, this post-learning reduction appears compatible with auditory adaptation or habituation, as repeated auditory stimulation typically modulates neural responses in the auditory cortex (Lanting et al., 2013; Todorovic et al., 2011). Indeed, repetition-related changes were also observed in the middle-latency obligatory components elicited by the initial phonemes, which were identical across all pseudowords: N1m attenuation showed a trend, whereas P2m enhancement reached statistical significance. The latency of these responses indicates that they were elicited by the initial phoneme, making repetition-related adaptation a plausible account of these early changes (Ross & Tremblay, 2009; Wong et al., 2024). The more pronounced and temporally extended post-UP attenuation, however, may reflect familiarization at a different representational level. It emerged only after the phoneme sequence had become distinctive of an individual pseudoword and may therefore reflect experience-dependent changes in processing these specific phonological word forms. This interpretation is consistent with Rauschecker et al. (2008), who reported repetition-related reductions in left, but not right, superior temporal activity following repeated exposure to novel pseudowords and covert articulation. This reduction was interpreted as reflecting more efficient processing of learned phonological word-like forms within a left-lateralized language network.

A similar suppression of neural population responses associated with whole-object familiarity has been documented in the human visual system (Ishai et al., 2004) and in non-human primates (Koyano et al., 2023). In macaques, familiarity suppression has been observed not only in the inferotemporal cortex but also in the early visual area V2 (Huang et al., 2018). Importantly, familiarity-related suppression of neural population responses has been linked to experience-dependent sharpening of neuronal representations: familiar stimuli increasingly engage a smaller, more selective neuronal population, while responses of less selective neurons are attenuated, reducing the overall population response (Freedman et al., 2006; Woloszyn & Sheinberg, 2012).

This interpretation may also help explain the present findings, in which repeated active retrieval was accompanied by a reduction in the overall population response reflected in auditory cortical activity. Whether this attenuation was accompanied by increased selectivity of neural populations representing the learned phoneme sequences as integrated perceptual units is considered below.

Importantly, familiarization-related attenuation followed a non-linear trajectory rather than accumulating progressively across sessions. It was pronounced at the end of Day 1, markedly diminished, though not abolished, after overnight sleep, approaching the pre-learning response level (Fig. 3), and then re-emerged following further retrieval on Day 2, exceeding its initial magnitude. Although cumulative retrieval may have contributed to this enhancement, the non-linear pattern also raises the possibility that offline processes during the overnight interval, including sleep-dependent reorganization of newly acquired representations (Klinzing et al., 2019), influenced their subsequent neural expression.

The most important finding of our two-day study was the emergence of a neural distinction between APWs and NPWs only after overnight sleep and additional retrieval. At the end of Day 1 and at the beginning of Day 2, familiarization-related changes were observed predominantly in bilateral auditory areas (Fig. 4), with no significant differences between the two pseudoword types (Fig. 5). By contrast, following the second-day retrieval session, APWs elicited stronger responses than NPWs, with the largest source-level effects in the two cortical areas in the left hemisphere: the anterior temporal lobe and the dorsal pericentral, predominantly somatosensory, cortex (Fig. 6). Because both pseudoword types underwent the same exposure and retrieval procedures, this differential response is unlikely to reflect generic effects of repetition or phonological familiarity. Rather, it suggests that the acquired action associations had begun to influence the neural responses elicited by the pseudowords during passive listening.

Notably, this differentiation emerged against the background of continuing familiarization-related attenuation. Thus, increasing familiarity with the phonological forms may have been accompanied by greater differentiation of neural responses to individual learned items, consistent with evidence for experience-dependent sharpening of neuronal selectivity in the monkey visual cortex (Freedman et al., 2006; Woloszyn & Sheinberg, 2012). In this context, the stronger post-UP response to APWs may reflect the emergence of more differentiated representations of pseudowords carrying acquired action associations. Interestingly, MacGregor et al. (2012) reported stronger MEG responses to familiar words than to acoustically matched pseudowords shortly after the respective uniqueness points, with the effect maximal over left frontotemporal sensors. They interpreted this enhancement as reflecting lexicality and the activation of established lexical representations. Although the pseudowords in our study were not necessarily integrated into the existing lexical system, the stronger post-UP response to APWs may similarly reflect the emergence of more differentiated, word-like representations through associative learning.

The involvement of the left ATL in the enhanced response to newly learned APWs is compatible with the hub-and-spoke model of semantic memory, which proposes that the ATL acts as a transmodal hub integrating information from distributed modality-specific systems—including sensory, motor, and linguistic features—into coherent conceptual representations (Patterson & Lambon Ralph, 2016). The left temporal pole has also been implicated in retrieving words for unique entities, including familiar persons and landmarks (Miceli et al., 2000; Grabowski et al., 2001, 2003). From this perspective, processing APWs may place greater demands on conceptual integration because their acquired action associations need to be linked to the corresponding phonological forms, whereas NPWs lack comparable specific action associations. The left lateralization of the differential response is also consistent with MEG studies showing enhanced left-hemisphere responses to spoken word endings that disambiguate word identity (Holland et al., 2012; Cope et al., 2020). These findings suggest that the left ATL may contribute to linking newly acquired action-related information with phonological representations, although our results do not establish that the pseudowords had acquired fully integrated semantic representations.

The hub-and-spoke framework further predicts that the ATL contributes to the acquisition of novel conceptual knowledge (Rogers & McClelland, 2004). Supporting this prediction, Hoffman et al. (2013) showed that patients with semantic dementia could learn individual features of novel visual categories (e.g., shape, background color, or number of shapes), but were impaired in integrating these features into coherent representations that supported category discrimination. This finding suggests that the ATL is important not simply for learning individual associations, but for combining distinct features into integrated representations.

In our previous study, an enhanced ATL response to movement-associated pseudowords was already detectable after a single day of learning (Razorenova et al., 2020), whereas in the present study, a significant APW–NPW difference emerged only after overnight sleep and additional retrieval on the second day. This discrepancy may reflect individual variability in the pace of learning, resulting in differences in the strength of newly acquired associations at the group level and, consequently, in the detectability of ATL activity at an early stage of learning.

The emergence of a stronger ATL response at a later stage is consistent with independent evidence that ATL involvement in newly acquired associations may become more prominent following sleep. Using MEG, Nieuwenhuis et al. (2012) examined trial-by-trial correlations in induced high-gamma power across brain regions during retrieval of newly learned face–location associations. They found increased functional coupling of the ATL with the fusiform face area and posterior parietal cortex after overnight sleep, but not before. Although their study examined induced activity during active retrieval, rather than ERFs to passively presented stimuli as in the present study, the findings provide converging evidence that ATL participation in newly acquired associations may change across an overnight interval.

Alongside the ATL effect, the APW-specific response also involved the left dorsal pericentral cortex (Fig. 6). Notably, the largest part of this cluster was located predominantly in the primary somatosensory cortex, encompassing areas 1, 2, 3a, and 3b, rather than in the primary motor cortex. Sensorimotor activity was stronger for APWs than for NPWs, suggesting that the somatosensory response was selectively associated with pseudowords carrying acquired action associations. This pattern is reminiscent of recent findings from motor learning, showing that the somatosensory cortex, rather than the primary motor cortex, contributes to the encoding and retention of newly learned movements (Ebrahimi & Ostry, 2024; Ebrahimi et al., 2024). Thus, in both motor learning and action–word associative learning, newly acquired associations may be expressed, at least in part, through changes in somatosensory representations.

The localization of the response to the upper pericentral cortex is also notable because the four APWs referred to movements involving both hands and legs. The observed response may therefore reflect activity shared across pseudowords associated with different movements, rather than a representation of any particular effector. This possibility is compatible with evidence that movement-related information is distributed beyond canonical body-part representations in primary somatosensory cortex (S1). Using multivariate fMRI, Muret et al. (2022) showed that information about body parts and specific actions could be detected across S1, including in regions outside their primary somatotopic representations. Such distributed coding could contribute to a common somatosensory response to pseudowords associated with different movements.

Another notable finding was the predominantly left-lateralized APW–NPW difference, despite involvement of both left and right extremities in the learned motor responses. One possibility is that the newly acquired action associations became linked to the left-lateralized language network. This interpretation is compatible with the evidence that language and fine-motor regions exhibit stronger functional interactions within the left hemisphere (Gotts et al., 2013), as well as with meta-analytic evidence for sensorimotor involvement in action-language processing (Courson & Tremblay, 2020; Giacobbe et al., 2022). However, these findings do not establish that the left-lateralized response in our study specifically reflects language–sensorimotor integration, which remains one possible explanation.

Finally, the temporal profiles raise the possibility of an interaction between the ATL hub and sensorimotor regions. ATL activity emerged earlier and extended into the onset of the somatosensory response, with the late ATL and early somatosensory effects partially overlapping. This pattern is compatible with a potential ATL-to-somatosensory influence, as suggested by Chiou and Lambon Ralph (2019), who reported stronger directional coupling from the ATL to action-sensitive regions during semantic processing. However, without direct measures of connectivity, such an influence remains speculative.

More broadly, the observed changes in neural responses may be considered within the framework of memory consolidation as a time-dependent transformation of newly acquired representations, supported by their reactivation during both wakefulness and sleep (Dudai et al., 2015). In our study, the overnight interval alone was insufficient for the emergence of action-related differentiation between APWs and NPWs. This differentiation became evident only after further retrieval on the second day, suggesting that offline processes and subsequent active retrieval may jointly contribute to the development of more differentiated representations of newly learned spoken word forms.

### Limitations and future directions

Several limitations should be acknowledged. First, our findings suggest that neither a single day of retrieval practice nor the putative overnight consolidation was sufficient, on its own, to produce a differential response to action-related pseudowords; the effect emerged only after further retrieval on the second day. Given that both sleep and retrieval practice contribute to memory consolidation (Diekelmann & Born, 2010; Crowley et al., 2019), the present design cannot determine whether the emergence of this differential response reflects the contribution of distributed retrieval across an overnight interval or simply the greater amount of practice achieved by that point. Disentangling these possibilities would require comparing massed learning, completed within a single day, with an equivalent amount of retrieval distributed across days and separated by overnight sleep. The present findings provide a rationale for such an experimental design, which could clarify the respective contributions of massed versus distributed retrieval to the emergence of newly acquired action-related representations. Nevertheless, the emergence of the differential neural response only after additional retrieval on the second day favors a contribution of distributed retrieval across an overnight sleep, consistent with evidence that spacing retrieval sessions enhances learning and long-term retention (Carpenter et al., 2022; Kim & Webb, 2022).

Second, although the involvement of the ATL and left-hemisphere sensorimotor regions suggests that the pseudowords acquired action-related, semantic-like representations, our findings do not establish whether these representations became integrated into the existing lexical system. Future studies should combine behavioral markers of lexical integration, such as lexical competition (Palma & Titone, 2021), with neural measures of the automatic reactivation of newly acquired action associations. This approach would help establish whether, when, and how newly learned action-related pseudowords become integrated into existing lexical and semantic networks.

## Conclusion

Overall, our findings indicate that learning novel pseudowords associated with body movements leads to spontaneous reactivation of acquired action associations during passive listening. Against a background of gradual familiarization with the phonological forms, movement-related pseudowords elicited stronger responses in the left anterior temporal and somatosensory cortices, suggesting the emergence of more differentiated representations incorporating action-related information. Importantly, this differential response emerged only after the overnight interval and additional retrieval on the second day, indicating that offline processes during sleep alone were insufficient to produce this differentiation. Rather, further retrieval following the overnight interval appears to be important for the emergence of action-related representations that can be spontaneously reactivated during subsequent processing of newly learned spoken word forms.

## Acknowledgments

The study was conducted at the unique research facility “Center for Neurocognitive Research (MEG-Center)” of Moscow State University of Psychology and Education (MSUPE).

## Data availability statement

The data that support the findings of this study are available from the corresponding author, upon reasonable request.

## Author Contributions

A.M.R.: Conceptualization, Formal Analysis, Data Curation, Methodology, Visualization, Writing – Original Draft. A.A.P.: Formal Analysis, Methodology, Visualization, Writing – Original Draft. A.O.P.: Data Curation, Investigation, Writing – Review & Editing. B.V.C.: Validation, Supervision, Writing – Review & Editing. T.A.S.: Validation, Supervision, Methodology, Writing – Original Draft.

All authors have read and approved the final manuscript.

